# Multiplex PCR Across the Evolving Landscape: Bioinformatic and Laboratory Evaluation of MPXV and Orthopoxvirus Target Reactivity

**DOI:** 10.64898/2026.12.04.771516

**Authors:** Jarosław Wełeszczuk, Jagoda Pierścińska, Barbara Kosińska-Selbi, Justyna Kowalczyk, Sven Reister, Luis Peñarrubia, Gemma Pueyo, Sara Jiménez-Guzmán, Àfrica Arroyo, Francesc Benitez, Anna Blacha, Davide Manissero, Marc Destito, Arnold Bosman

**Affiliations:** QIAGEN Wrocław Sp. z o.o., Wrocław, Poland; QIAGEN GmbH, Hilden, Germany; QIAGEN Barcelona (STAT-Dx Life S.L.), Esplugues de Llobregat, Barcelona, Spain; QIAGEN Ltd, Manchester, United Kingdom; QIAGEN Ltd, Citylabs 2.0, Hathersage Road, Manchester, M13 0BH, UK; QIAGEN AG, Garstilgweg 8, 8634 Hombrechtikon, Switzerland; Transmissible BV, Houten, Netherlands

**Keywords:** QIAstat-Dx® VV Panel, monkeypox virus (MPXV), orthopoxviruses (OPXV), bioinformatic analysis, multiplex real-time PCR, genomic surveillance, early warning system

## Abstract

Monkeypox virus (MPXV) remains a public health concern following the global Clade II outbreak of 2022 and the emergence of Clade Ib in Central Africa in 2023–2024. These events highlight the importance of evaluating whether molecular tools maintain analytical target reactivity across the evolving diversity of MPXV and related Orthopoxviruses (OPXV).

The QIAstat-Dx® Viral Vesicular (VV) Panel is a Research Use Only (RUO) multiplex PCR panel with three assays targeting MPXV Clade I, MPXV Clade II, and a broad OPXV region. We evaluated its predicted and observed analytical target reactivity in two steps: (1) bioinformatic analysis of predicted target coverage and potential off-target reactivity using public MPXV and OPXV genomes meeting predefined criteria; and (2) laboratory testing of four external quality assessment panels, synthetic DNA constructs representing an OPXV target-region variant, and six characterised MPXV research specimens (Clades Ia, Ib, IIa and IIb).

After sequence filtering and mismatch assessment, no plausible off-target reactivity candidates remained. All target-region analysable OPXV, MPXV Clade Ia and Clade II sequences were predicted to show the expected reactivity. Clade Ib, which carries a deletion overlapping the Clade I assay target, was predicted to react only with the OPXV assay. These findings describe predicted coverage, not clinical sensitivity or specificity. Laboratory results were consistent with the predictions, and both Clade Ib specimens showed the predicted OPXV-only pattern. In a few low-template samples, a clade-specific target remained reactive while the OPXV target was reactive in fewer replicates or not at all. Analytical sensitivity was not assessed.

The multiplex design thus provides complementary target reactivity for Clade Ia and Clade II, whereas Clade Ib depends on a single target and cannot be distinguished from other OPXV by an OPXV-only result. The results describe analytical target reactivity under research-use conditions and do not establish diagnostic performance.

## Introduction

In 2022, an unprecedented international spread of monkeypox virus (MPXV) Clade II prompted the World Health Organization (WHO) to declare it a Public Health Emergency of International Concern (PHEIC) [1]. Although the emergency status was lifted in May 2023, the emergence and spread of a more virulent Clade Ib (belonging to a new Congo Basin subclade) in Central Africa in 2023 led WHO to reissue the global health emergency in August 2024 [2]. According to the WHO Global Mpox Trends dashboard, as of March 2026, more than 175,000 confirmed mpox cases had been reported across 144 countries worldwide [3]. MPXV is a double-stranded DNA virus, a member of *Orthopoxvirus* (OPXV) and closely related to the variola virus, the causative agent of smallpox [2, 4, 5]. As suggested by its original name (monkeypox virus), MPXV was first identified in long-tailed macaques; however, subsequent studies demonstrated its presence in a wide range of animal species, and the first human case was reported in 1970 [5]. Although clinical symptoms are typically less severe than those of smallpox, MPXV infection can cause severe disease and may be fatal in vulnerable populations, including children, immunocompromised individuals, and pregnant women [2, 6, 7, 8]. Recent global outbreaks of MPXV have highlighted the importance of continued surveillance of MPXV and its evolving genetic diversity.

QIAGEN’s Early Warning System (EWS) is a proactive and standardised process designed to review, record, and act upon public health signals from selected international public health intelligence sources. The primary aim of the EWS is to identify emerging public-health signals that may warrant further scientific assessment of pathogens relevant to molecular detection technologies. The system is embedded within a more comprehensive Early Warning, Alert, and Response System (EWAR), which includes threat detection, assessment, scenario building, decision-making, and monitoring. By systematically collecting and analysing data from multiple sources, the EWS ensures that QIAGEN is aware of emerging public health threats and can take timely action to address them. Signals identified as potentially relevant undergo further scientific review by subject matter experts to determine whether additional investigation is warranted. The close collaboration between different departments ensures that the signals are reviewed from multiple perspectives, including product availability, medical and public health impact.

The present study does not evaluate the performance, timeliness, sensitivity, or operational effectiveness of the Early Warning System itself; rather, it focuses exclusively on the predicted and observed target reactivity of the MPXV and Orthopoxvirus assays included in the QIAstat-Dx® Viral Vesicular (VV) Panel. Routine EWS surveillance activities identified the emergence and continued evolution of MPXV lineages, including the appearance and geographic expansion of MPXV Clade Ib during 2023–2024, as a signal requiring further analytical assessment. Continuous review of available genomic and epidemiological information indicated that recently circulating MPXV variants contained sequence patterns with potential relevance to molecular target reactivity, prompting expert review to determine whether ongoing genomic evolution could affect the expected target-reactivity patterns of the MPXV Clade I, MPXV Clade II, and general OPXV assays included in the QIAstat-Dx® VV Panel. This review concluded that additional bioinformatic and laboratory investigation was warranted, leading to initiation of the study described here (Figure 1).

**Figure 1.**
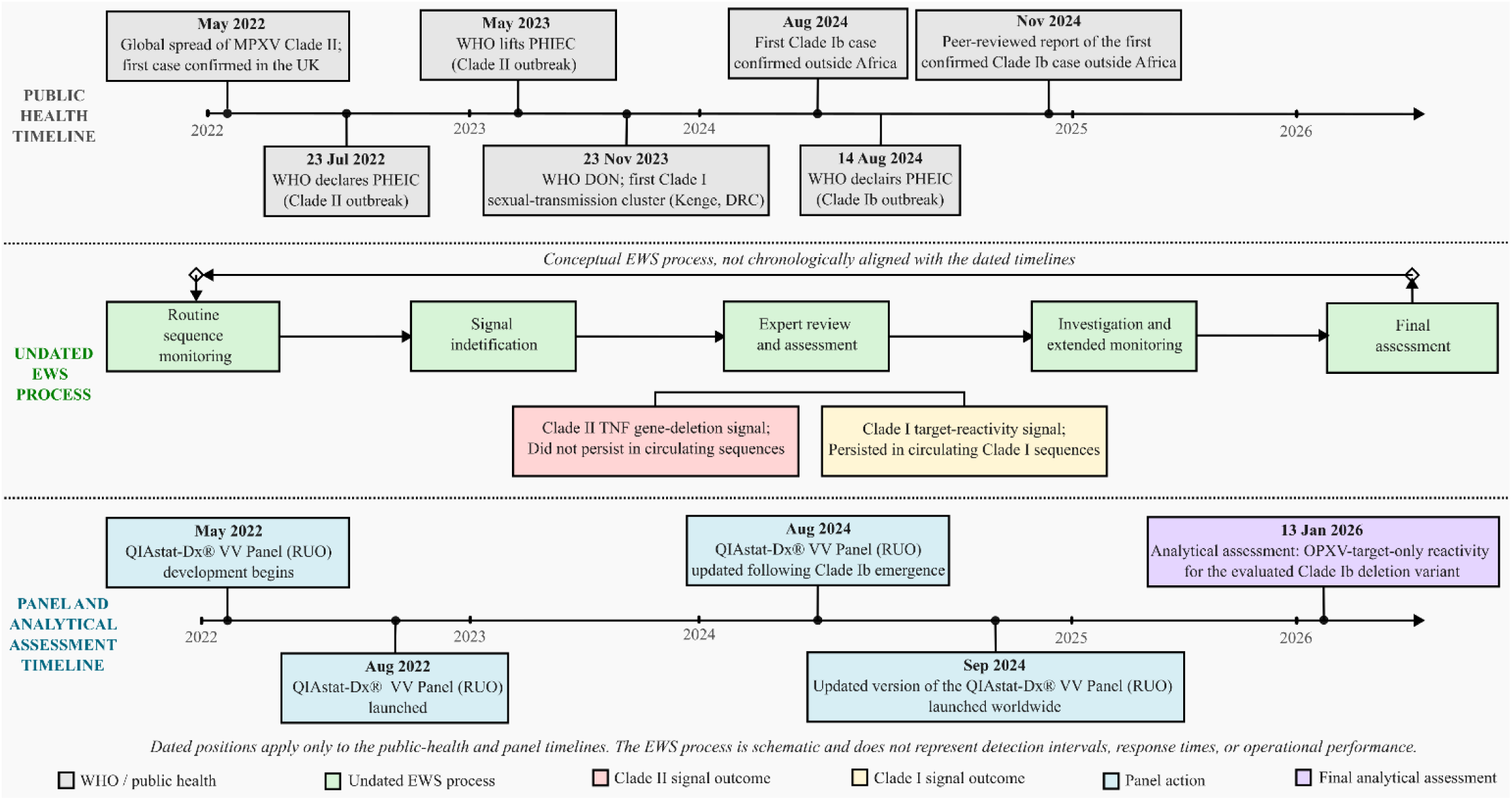
Early warning activities leading to analytical evaluation of MPXV target reactivity. The figure places the analytical evaluation described in this study within the context of selected public-health milestones and the QIAGEN Early Warning System (EWS). The upper timeline (grey) shows the global spread of MPXV Clade II and the first confirmed United Kingdom case in May 2022; the declaration of a World Health Organization (WHO) Public Health Emergency of International Concern (PHEIC) in July 2022 and its lifting in May 2023; the November 2023 WHO Disease Outbreak News (DON) report describing a Clade I sexual-transmission cluster in Kenge, Democratic Republic of the Congo (DRC); the first confirmed Clade Ib case outside Africa in August 2024; the August 2024 PHEIC declaration; and the November 2024 publication of the peer-reviewed report of that first case outside Africa. The middle section (green) depicts the undated EWS workflow: routine sequence monitoring, signal identification, expert review and assessment, investigation and extended monitoring, and final assessment. The return arrow indicates continued monitoring following assessment. Two surveillance findings are shown: a Clade II tumour necrosis factor (TNF) receptor gene-deletion signal that did not persist in circulating sequences (red), and a Clade I target-reactivity signal that persisted in circulating Clade I sequences (yellow). The lower timeline shows QIAstat-Dx Viral Vesicular (VV) Panel research use only (RUO) development beginning in May 2022, launch in August 2022, an update following Clade Ib emergence in August 2024, and worldwide launch of the updated version in September 2024 (blue). The final analytical assessment, dated 13 January 2026 (purple), showed the expected OPXV-target-only reactivity pattern in the evaluated Clade Ib materials carrying a deletion overlapping the Clade I assay target region. Dated positions apply only to the upper and lower timelines. The EWS workflow is conceptual and is not chronologically aligned with either timeline; its spacing and arrows do not represent detection intervals, response times, or operational performance. The analytical findings describe target reactivity under the evaluated research conditions and do not establish diagnostic performance. **Abbreviations:** DON, Disease Outbreak News; DRC, Democratic Republic of the Congo; EWS, Early Warning System; MPXV, monkeypox virus; OPXV, orthopoxvirus; PHEIC, Public Health Emergency of International Concern; RUO, research use only; TNF, tumour necrosis factor; VV, Viral Vesicular; WHO, World Health Organization.

The QIAstat-Dx® Viral Vesicular Panel is a Research Use Only (RUO) multiplex real-time polymerase chain reaction (PCR) panel designed to detect viral pathogens associated with vesicular lesions for research purposes. The panel combines bioinformatic assay-design assessment with PCR technology and includes targets for MPXV Clade I, MPXV Clade II, a broad OPXV genomic region, herpes simplex virus type 1 (HSV-1), herpes simplex virus type 2 (HSV-2), human herpesvirus 6 (HHV-6), varicella-zoster virus (VZV; HHV-3), and enteroviruses. This multiplex design enables the evaluation of MPXV clades and general OPXV target together with other viral targets relevant to research evaluation of vesicular-lesion-associated viral material. The panel uses primers and fluorescent probes selected to support target-specific amplification while minimising potential off-target reactivity between the organisms covered by the panel. It is implemented in an integrated cartridge-based workflow compatible with the QIAstat-Dx® Analyzers, comprising automated sample processing, genomic DNA extraction, PCR amplification, and instrument-generated target-signal interpretation. The overall workflow is completed within approximately one hour. This integrated and streamlined format allows researchers to evaluate multiple viral target reactivity patterns within a single cartridge run. For MPXV and OPXV characterisation, the panel incorporates three PCR assay designs derived from previously described Centers for Disease Control and Prevention (CDC) assays for general OPXV and MPXV clade-associated targets [9,10]. The combination of reactive and non-reactive MPXV and OPXV targets provides research information on Clade Ia-associated, Clade II-associated, and general OPXV reactivity. Clade Ib, however, is expected to produce a distinct reactivity pattern relative to Clade Ia and Clade II, which is examined in detail later in this study.

The objective of this study was to evaluate the predicted and observed analytical target reactivity of the three PCR assays included in the QIAstat-Dx® VV Panel. The evaluation combined bioinformatic assessment of MPXV and OPXV target-region coverage and potential off-target reactivity with laboratory testing of external quality assessment (EQA) materials, synthetic DNA constructs, and characterised MPXV research specimens. It does not evaluate the analytical performance of the other viral targets included in the panel and does not establish target-specific analytical sensitivity or diagnostic performance.

## Materials and Methods

### QIAstat-Dx® Viral Vesicular Panel and study design

The QIAstat-Dx® VV Panel is a RUO molecular assay based on real-time PCR technology. The assay is implemented in an integrated cartridge-based system compatible with the QIAstat-Dx Analyzer 1.0 and 2.0, enabling automated sample processing, nucleic acid extraction, amplification, and instrument-generated target signal interpretation under the study conditions. The QIAstat-Dx® Viral Vesicular (VV) Panel detects and differentiates eight viral targets: MPXV Clade I, MPXV Clade II, OPXV, herpes simplex virus type 1 (HSV-1), herpes simplex virus type 2 (HSV-2), human herpesvirus 6 (HHV-6), varicella-zoster virus (VZV), and enterovirus. The present study focused on three PCR assays targeting distinct genomic regions associated with MPXV Clade I, MPXV Clade II, and a broad OPXV target, together with the corresponding controls used to assess run validity. Primer and probe design was further supported by Basic Local Alignment Search Tool (BLAST) homology analyses against curated databases to assess predicted target coverage and potential off-target reactivity [11]. Depending on the assay evaluated, the analyses included MPXV and non-MPXV Orthopoxvirus species, such as Variola virus, Vaccinia virus, and Cowpox virus, as well as unrelated viral pathogens associated with vesicular lesions.

Since 2019, pandemic preparedness has become a prominent global priority among policymakers and researchers. In this context, numerous studies and surveillance initiatives have focused on evaluating molecular detection approaches and genomic-monitoring strategies for respiratory viruses, including influenza viruses and SARS-CoV-2, where ongoing viral evolution can affect assay design, target coverage, and result interpretation [12]. Multiple EWS prototypes have been described in the literature; however, they share a common goal of monitoring signals that may indicate emerging infectious disease threats and warrant further research evaluation. Approaches range from traditional EWS, characterised by manual data entry and statistical analysis, to more advanced and rapidly operating systems based on electronic health records, which are commonly used in hospital settings [13]. AI-enabled EWS have also been described, including systems that apply machine learning, deep learning, and natural language processing to integrate epidemiological, web-based, environmental, people mobility, laboratory, or other surveillance data streams. Examples discussed in the literature include HealthMap, BlueDot, and EPIWATCH, although their implementation is associated with recognised challenges, including data quality, model transparency, integration with public health workflows, and ethical considerations [14]. An especially interesting prototype for identifying disease outbreaks utilises high-throughput sequencing datasets generated from libraries constructed using untargeted shotgun sequencing [15]. The proposed prototype could employ a metagenomic read classifier to flag the presence of potential pathogens in the sample. Detection would subsequently trigger additional analyses, including in-depth genomic characterisation of the identified pathogen. Importantly, an effective EWS considers cost-effectiveness, social acceptance, and legal and ethical aspects during development to ensure its applicability to public health needs [13].

Following the SARS-CoV-2 outbreak, QIAGEN extended an EWS to support infectious disease surveillance for additional pathogens. The QIAstat-Dx® VV Panel was developed as a response to the MPXV signal reported in 2022 and the subsequent emergence, divergence, and spread of a new MPXV Clade Ib during 2023–2024. Data for the EWS are gathered from a wide range of international repositories and surveillance platforms. In addition to genomic data streams such as the National Center for Biotechnology Information (NCBI) or Global Initiative on Sharing All Influenza Data (GISAID), the EWS systematically collects epidemiological intelligence from globally recognised institutions, including the WHO, CDC, European Centre for Disease Prevention and Control (ECDC), and official national and regional public health authorities [16, 17]. Furthermore, scientific literature, including peer-reviewed journals and preprint platforms such as medRxiv and bioRxiv, is continuously monitored for new findings related to viral evolution, transmission, and clinical characteristics. The QIAGEN EWS process is based on multiple steps. Initially, incoming surveillance reports undergo established pre-screening, while epidemiologists analyse the data to assess outbreak credibility and potential public health impact. In addition, screening of sequences utilises algorithms designed to detect incomplete, duplicate, or low-quality records, as well as entries that do not conform to current taxonomic conventions. After this, oligonucleotide compatibility is evaluated. The resulting evidence streams are reviewed by subject matter experts to assess the reliability of the underlying data and their potential relevance to assay target reactivity. In instances where complex or ambiguous findings arise, external subject matter experts or public health partners may be consulted to validate data or adjudicate challenging cases. Continuous trend analysis is a hallmark of QIAGEN EWS, with the compiled database supporting both retrospective and prospective reviews. Surveillance findings undergo routine review to identify emerging pathogen variants or epidemiological developments that may warrant additional analytical investigation. Relevant observations and analytical conclusions are recorded to support traceability of the review process. The system is designed as a dynamic framework in which identified discrepancies or emerging trends can inform subsequent adjustments to database queries, review criteria, or panel design, where appropriate. Such a multilayered approach supports ongoing adaptation to emerging and evolving public health threats.

### Bioinformatic assessment of potential off-target reactivity

Potential off-target reactivity was assessed using a BLAST-based bioinformatic analysis. The “somewhat similar sequences” option was used to identify sequence matches between the assay oligonucleotides and organisms outside the intended target groups.

For each BLAST run, the search excluded the target pathogen corresponding to the respective primer–probe set to identify sequences matching the primers and probes that did not belong to the intended target. In addition, vector sequences, uncultured or environmental sample sequences, and synthetic sequences were excluded, as these are unlikely to be present in research-use specimens. For the general OPXV assay, the following taxa were excluded from the off-target reactivity analysis: Variola virus (taxid: 3431487), Monkeypox virus (taxid: 3431483), Cowpox virus (taxid: 3431481), Camelpox virus (taxid: 3431480), Ectromelia virus (taxid: 3431482), Taterapox virus (taxid: 3431486), Raccoonpox virus (taxid: 3431484), Skunkpox virus (taxid: 3431485), Volepox virus (taxid: 3431488), Borealpox virus (taxid: 2602439), Abatinomacacopox virus (taxid: 2734574), Akhmetapox virus (taxid: 2200830), Cowpox Vaccinia virus (taxid: 467146), Orthopoxvirus GCP2010 (taxid: 1631191), Orthopoxvirus GCP2013 (taxid: 1631192), Orthopoxvirus sp. (taxid: 2035302), Orthopoxvirus (taxid: 10242), and Vaccinia virus (taxid: 10245). For both MPXV assays, only Monkeypox virus (taxid: 3431483) was excluded. All taxids were obtained from the NCBI Taxonomy database [18].

In all cases, BLAST searches were run with a maximum of 5,000 hits using the default scoring parameters. Based on the obtained data, which include the query coverage and the percentage identity parameters of the BLAST hits, hits with less than 70% identity were filtered out. This BLAST analysis was performed separately for each individual oligonucleotide (forward primer, reverse primer, and labelled probe) included in each PCR assay. Subsequently, BLAST hits shared by all three oligonucleotides within a given assay were combined to identify sequences to which all three oligonucleotides could bind. The assay primer and probe sequences were then mapped to the identified sequences using Geneious Prime software (version 2025.2.2) for calculation of amplicon size and evaluation of mismatches [19]. Genomic sequences with a predicted amplicon larger than 500 bp were considered unlikely to be detected. Furthermore, the criticality of observed mismatches was classified according to the criteria outlined in Table 1 based on their probable impact. These criteria are commonly used in QIAGEN bioinformatic assessments [20].

**Table 1.**
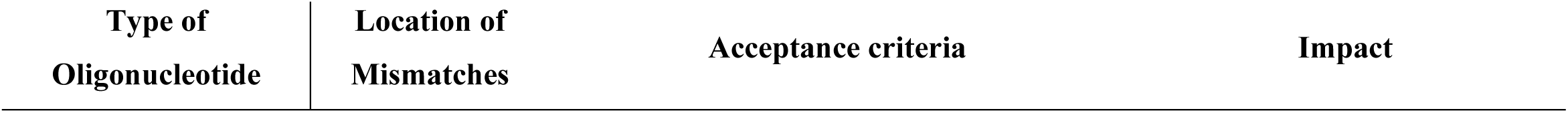
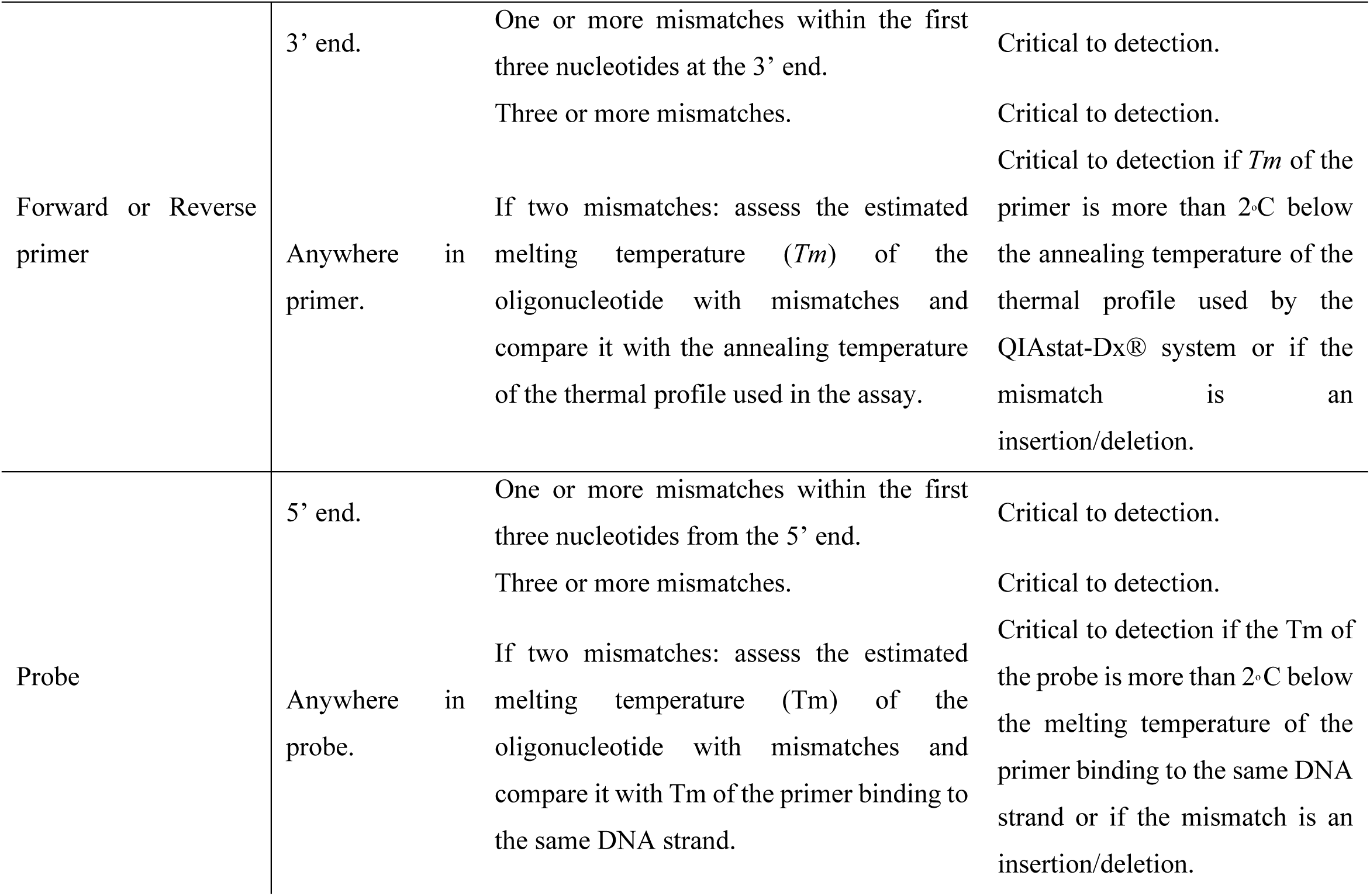
Impact of mutations on oligonucleotide performance.

Sequences predicted not to be amplified because of critical mismatches were excluded from further consideration, as they were considered unlikely to produce off-target reactivity. The remaining candidates were evaluated using predefined relevance filters, and only sequences considered plausible off-target reactivity candidates were retained.

### Bioinformatic assessment of predicted target reactivity

All sequences included in the bioinformatic predicted target-reactivity analysis were collected from GISAID and NCBI databases: GISAID was used as the source for MPXV, given its larger sample volume and integrated classification filter, while NCBI provided broader coverage of OPXV sequences. Table 2 summarises the genome sequences retrieved from both databases.

**Table 2.** Number of genome sequences initially retrieved for bioinformatic evaluation.

| **Analysed period** | **Target organism** | **No. of genome sequences retrieved** |
|---|---|---|
| All available sequences until 30 June 2025 | MPXV Clade Ia | 634 |
|  | MPXV Clade Ib | 313 |
|  | MPXV Clade IIa | 92 |
|  | MPXV Clade IIb | 11,388 |
| All available sequences until 15 November 2025 | General OPXV | 3,919 |

All MPXV genome sequences were retrieved from the GISAID database on 8 September 2025 using its integrated search engine, applying clade-specific filters to directly select sequences assigned to Clade Ia, Clade Ib, Clade IIa, and Clade IIb [21]. The “low cov. excl” quality filter was applied to exclude sequences containing more than 25% Ns, which represents an undetermined or unknown nucleotide; and no other GISAID quality-exclusion options were used. A total of 12,427 sequences available up to 30 June 2025 were downloaded and imported into Geneious Prime software. In addition, 3,919 Orthopoxvirus genus sequences, including Camelpox, Cowpox, Vaccinia, and Variola, were retrieved from the NCBI Nucleotide database on 19 November 2025, comprising records available up to 15 November 2025. Alaskapox virus was excluded from the analysis because only a single sequence was available. Four predefined dataset-level criteria were subsequently applied to exclude sequences from the analysis: (i) shorter than 200 bp; (ii) synthetic sequences, clones, and synthetic mutants; (iii) sequences not covering the target region; and (iv) sequences with low coverage within the target region.

Currently, the three assay designs — targeting MPXV Clade I (CDC-CB), Clade II (CDC-WA), and general OPXV (CDC-OPXV) — cover the following genes: *D14L* responsible for *IFN-β* inhibitor (MPXV Clade I assay); *J2L/R TNF* which encodes a *TNF* receptor mimic (MPXV Clade II assay), and *F8L* gene which covers DNA polymerase catalytic subunit (OPXV assay) [9, 10]. The Clade II assay target is present in two genomic copies since the gene is embedded within the palindromic inverted terminal repeat (ITR) regions duplicated at both termini of the MPXV genome. Those designs have been developed according to the CDC recommendations to target a viral essential gene (e.g., the CDC Non-variola Orthopoxvirus (NVO) test) as part of a testing strategy to ensure MPXV cases are not missed [9].

Sequence mapping was performed using Geneious Prime software (version 2025.2.2). MPXV sequences were aligned to reference genomes NC_003310.1 and NC_063383.1 for Clade I and Clade II respectively. OPXV species sequences were mapped to respective reference genomes: NC_003391 (Camelpox), NC_003663 (Cowpox), NC_006998.1 (Vaccinia), and NC_001611.1 (Variola). Subsequently, all oligonucleotides were included in the sequence alignment, and expected analytical coverage of each genome was evaluated with the same acceptance criteria as described in Table 1. In this case, sequences were classified as predicted reactive when the complete target region was analysable and no mismatch pattern meeting the predefined critical-impact criteria was identified. Sequences containing ambiguous bases or potentially critical mismatch patterns were re-evaluated by manual inspection of the target-region alignment against the relevant reference.

### Laboratory evaluation of target reactivity

Following the bioinformatic assessments of predicted target reactivity and potential off-target reactivity, the QIAstat-Dx® VV Panel underwent laboratory evaluation to compare the observed target-reactivity patterns with the bioinformatic predictions. Testing was mainly performed using Quality Control for Molecular Diagnostics (QCMD, Glasgow, Scotland) panels. The QCMD standardised panels contained controlled quantities of MPXV and other OPXV species. Forty samples from four consecutive QCMD panels, POX22, POX23, POX24, and POX25, were tested in duplicate using QIAstat-Dx® VV Panel cartridges. The laboratory evaluation was designed to assess observed target reactivity patterns, agreement between replicate results, and concordance with the bioinformatic predictions in the evaluated research materials. In addition, since QCMD panels did not include any MPXV Clade Ib specimens, additional reference-typed MPXV strains were also included in the analysis, tested in a single replicate. Representative samples of all main MPXV genotypes were collected from characterised research specimens obtained at the German Consultant Laboratory for Poxviruses (ZBS 1, Robert Koch Institute, Berlin, Germany). The sample set included two MPXV Clade Ia, two Clade Ib, one Clade IIa, and one Clade IIb. The characterised research specimens consisted of lesion-swab material collected in either viral transport medium (VTM) or phosphate-buffered saline (PBS). Nucleic acid extraction was performed either directly from characterised research specimens or from cell culture supernatants following initial virus cultivation on Vero6 cells (#85020206, ECACC), using the QIAamp DNA Blood Kit (QIAGEN) according to the manufacturer’s instructions. MPXV real-time PCR was conducted as previously described [23]. For QIAstat-Dx® testing, samples were diluted in PBS to the desired concentrations and subsequently analysed using the QIAstat-Dx® VV Panel (QIAGEN).

Any cartridge failures, invalid runs, or control-related anomalies observed during testing are reported in Supplementary File 4. All laboratory analyses reported in Table 5 were performed using QIAstat-Dx® VV Panel version V2 (RUO). Cartridge lot numbers for testing of the QCMD panels, characterised MPXV research specimens, and gBlock constructs are provided in Supplementary File 4.

Target results were called automatically by the QIAstat-Dx® VV Panel 2.0 software using the assay-specific interpretation algorithm with the default threshold and the standard amplification cycles. Runs were considered valid when the internal control met the software acceptance criteria described in the QIAstat-Dx® VV Panel handbook. For samples tested in duplicate, Ct values are presented as the mean (SD) of reactive replicates. Instances in which fewer than both replicates were reactive are identified in the table footnotes and detailed in Supplementary File S4.

Observed critical mismatches (criticality defined in Table 1) were tested in the laboratory to evaluate the possible loss of performance of the QIAstat-Dx® VV Panel. In these cases, 300 bp size artificial double-stranded-DNA (dsDNA) constructs (gBlocks) corresponding to the targeted region were designed and ordered from IDT (Coralville, IA, US). DsDNA gBlocks were resuspended in 1x TE Buffer following the manufacturer’s recommendations. Serial semilogarithmic dilutions were then prepared in a generic binding buffer for testing with commercial QIAstat-Dx® VV Panel cartridges. A total of five replicates were tested at each dilution, where the reference concentration was assigned to the last dilution with 5/5 positive replicates. The dsDNA gBlock containing the identified sequence variant was tested at three times the reference concentration, according to the approach described in official guidance for evaluating the impact of viral mutations on SARS-CoV-2 tests [22].

## Results

Bioinformatic analyses were performed to evaluate predicted target coverage and potential off-target reactivity across the retrieved MPXV and OPXV sequence datasets, providing a comprehensive assessment of the assay designs across the known genomic diversity included in the analysis, including the MPXV clades and OPXV species represented in the predefined datasets. Subsequent laboratory evaluation was conducted using QCMD materials, synthetic DNA constructs, and characterised MPXV research specimens to compare observed MPXV and OPXV target reactivity patterns with the bioinformatic predictions and to assess the expected reactivity patterns of the major MPXV clades and subclades. The evaluated materials included specimens characterised by high cycle threshold (Ct) values, though analytical sensitivity was not assessed (see Methods).

### Bioinformatic assessment of potential off-target reactivity

BLAST-based analyses were performed for all three PCR assays (OPXV, MPXV Clade I and MPXV Clade II) against all sequences available in the NCBI database as of 13 January 2026. The results are summarised in Table 3 and provided in detail in Supplementary File S1. Under the predefined sequence-filtering and mismatch criteria, no plausible off-target amplification candidates remained for the evaluated primer and probe sets.

**Table 3.** Candidate sequences identified during bioinformatic off-target reactivity assessment.

| **PCR assay** | **Shared BLAST hits after initial filtering<sup>1</sup>** | **Plausible off-target reactivity candidates after mismatch assessment<sup>2</sup>** | **Description<sup>3</sup>** |
|---|---|---|---|
| MPXV Clade I | 285 | 0 | All 285 sequences (8 Buffalopox virus, 11 Camelpox virus, 82 Cowpox virus, 1 Ectromelia virus, 3 Horsepox virus, 78 Vaccinia virus, 1 Rabbitpox virus, 1 Taterapox virus, 100 Variola virus) contained deletion of three consecutive nucleotides within the labelled probe binding region and were therefore predicted to be non-reactive with the MPXV Clade I assay. In addition, 18 of 82 Cowpox viruses also presented two mismatches in the reverse primer (Tm= 58.8<sup>o</sup>C). |
| MPXV Clade II | 0 | 0 | No sequences in the NCBI database were shared across all three oligonucleotides of the MPXV Clade II PCR assay. |
| OPXV | 0 | 0 | Twelve initial sequence matches corresponded to synthetic constructs or cloning vectors and were excluded during the initial filtering step; therefore, no shared BLAST hits remained for further mismatch assessment. |

1.- Common BLAST hits among the three oligonucleotides with a minimum of 70% sequence identity, after filtering for artificial or environmental sequences, and artificial constructs or cloning vectors.
2.- Plausible off-target reactivity candidates remaining after assessment according to the mismatch criteria in Table 1.
3.- See Supplementary File 1 for further details on the analysis.

Bioinformatic assessment of predicted target reactivity The final numbers of unique sequences, based on accession IDs, included in the bioinformatic assessment, for the period up to 30 June 2025 for MPXV and until 15 November 2025 for general OPXV, together with the predicted target-reactivity outcomes, are summarised in Table 4.

**Table 4.**
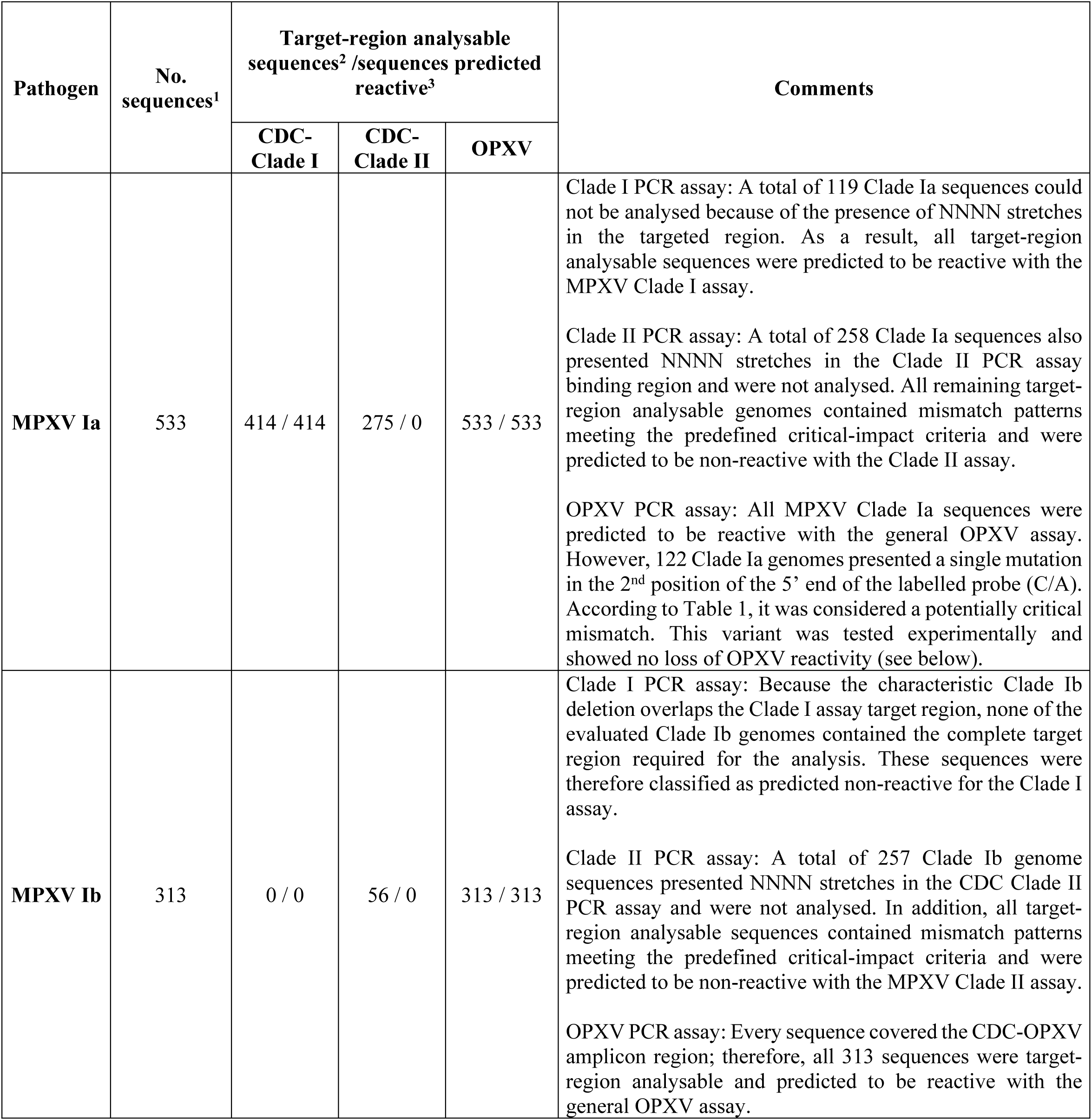
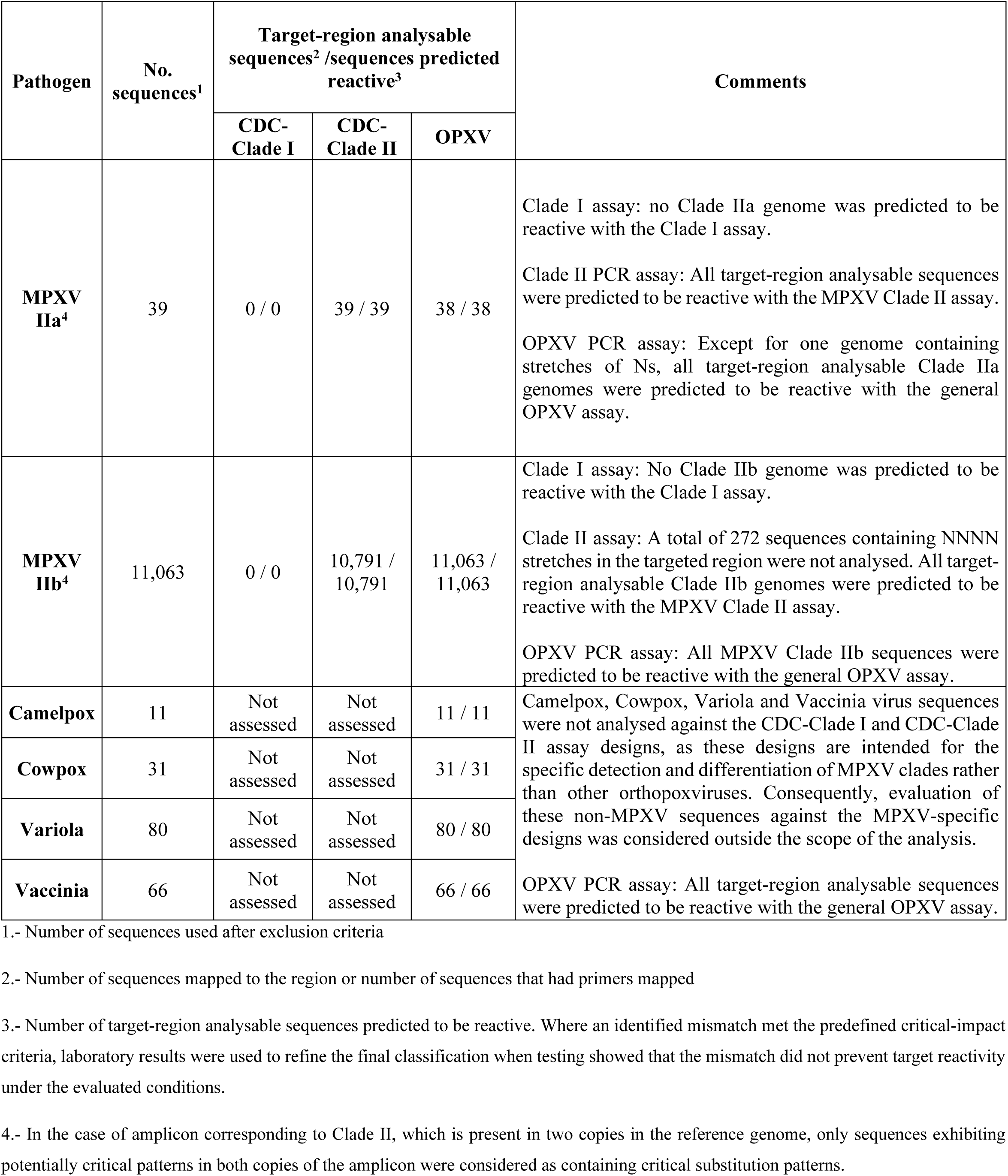
Predicted target reactivity among target-region analysable MPXV and OPXV sequences.

| **Pathogen** | **No. sequences<sup>1</sup>** | **Target-region analysable sequences<sup>2</sup> /sequences predicted reactive<sup>3</sup>** |  |  | **Comments** |
|  |  | **CDC-Clade I** | **CDC-Clade II** | **OPXV** |  |
|---|---|---|---|---|---|
| **MPXV Ia** | 533 | 414 / 414 | 275 / 0 | 533 / 533 | Clade I PCR assay: A total of 119 Clade Ia sequences could not be analysed because of the presence of NNNN stretches in the targeted region. As a result, all target-region analysable sequences were predicted to be reactive with the MPXV Clade I assay.<br>Clade II PCR assay: A total of 258 Clade Ia sequences also presented NNNN stretches in the Clade II PCR assay binding region and were not analysed. All remaining target-region analysable genomes contained mismatch patterns meeting the predefined critical-impact criteria and were predicted to be non-reactive with the Clade II assay.<br>OPXV PCR assay: All MPXV Clade Ia sequences were predicted to be reactive with the general OPXV assay. However, 122 Clade Ia genomes presented a single mutation in the 2<sup>nd</sup> position of the 5’ end of the labelled probe (C/A). According to Table 1, it was considered a potentially critical mismatch. This variant was tested experimentally and showed no loss of OPXV reactivity (see below). |
| **MPXV Ib** | 313 | 0 / 0 | 56 / 0 | 313 / 313 | Clade I PCR assay: Because the characteristic Clade Ib deletion overlaps the Clade I assay target region, none of the evaluated Clade Ib genomes contained the complete target region required for the analysis. These sequences were therefore classified as predicted non-reactive for the Clade I assay.<br>Clade II PCR assay: A total of 257 Clade Ib genome sequences presented NNNN stretches in the CDC Clade II PCR assay and were not analysed. In addition, all target-region analysable sequences contained mismatch patterns meeting the predefined critical-impact criteria and were predicted to be non-reactive with the MPXV Clade II assay.<br>OPXV PCR assay: Every sequence covered the CDC-OPXV amplicon region; therefore, all 313 sequences were target-region analysable and predicted to be reactive with the general OPXV assay. |
| **Pathogen** | **No. sequences<sup>1</sup>** | **Target-region analysable sequences<sup>2</sup> /sequences predicted reactive<sup>3</sup>** |  |  | **Comments** |
|  |  | **CDC-Clade I** | **CDC-Clade II** | **OPXV** |  |
| **MPXV IIa<sup>4</sup>** | 39 | 0 / 0 | 39 / 39 | 38 / 38 | Clade I assay: no Clade IIa genome was predicted to be reactive with the Clade I assay.<br>Clade II PCR assay: All target-region analysable sequences were predicted to be reactive with the MPXV Clade II assay.<br>OPXV PCR assay: Except for one genome containing stretches of Ns, all target-region analysable Clade IIa genomes were predicted to be reactive with the general OPXV assay. |
| **MPXV IIb<sup>4</sup>** | 11,063 | 0 / 0 | 10,791 / 10,791 | 11,063 / 11,063 | Clade I assay: No Clade IIb genome was predicted to be reactive with the Clade I assay.<br>Clade II assay: A total of 272 sequences containing NNNN stretches in the targeted region were not analysed. All target-region analysable Clade IIb genomes were predicted to be reactive with the MPXV Clade II assay.<br>OPXV PCR assay: All MPXV Clade IIb sequences were predicted to be reactive with the general OPXV assay. |
| **Camelpox** | 11 | Not assessed | Not assessed | 11 / 11 | Camelpox, Cowpox, Variola and Vaccinia virus sequences were not analysed against the CDC-Clade I and CDC-Clade II assay designs, as these designs are intended for the specific detection and differentiation of MPXV clades rather than other orthopoxviruses. Consequently, evaluation of these non-MPXV sequences against the MPXV-specific designs was considered outside the scope of the analysis.<br>OPXV PCR assay: All target-region analysable sequences were predicted to be reactive with the general OPXV assay. |
| **Cowpox** | 31 | Not assessed | Not assessed | 31 / 31 |  |
| **Variola** | 80 | Not assessed | Not assessed | 80 / 80 |  |
| **Vaccinia** | 66 | Not assessed | Not assessed | 66 / 66 |  |

1.- Number of sequences used after exclusion criteria
2.- Number of sequences mapped to the region or number of sequences that had primers mapped
3.- Number of target-region analysable sequences predicted to be reactive. Where an identified mismatch met the predefined critical-impact criteria, laboratory results were used to refine the final classification when testing showed that the mismatch did not prevent target reactivity under the evaluated conditions.
4.- In the case of amplicon corresponding to Clade II, which is present in two copies in the reference genome, only sequences exhibiting potentially critical patterns in both copies of the amplicon were considered as containing critical substitution patterns.

The sequence counts presented in Table 4 represent the final datasets remaining after application of the predefined exclusion criteria described above, including removal of low-quality genomes, incomplete target regions, short sequences, synthetic constructs, clones, and other records not suitable for target-reactivity assessment. For pathogen groups where exclusion was most pronounced — notably general OPXV reference species and MPXV Clade IIa — most excluded sequences lacked coverage of the amplicon region. A breakdown of excluded sequences by exclusion criterion, per pathogen group, is provided in Figure 2 to allow full reconciliation between Tables 2 and 4.

**Figure 2.**
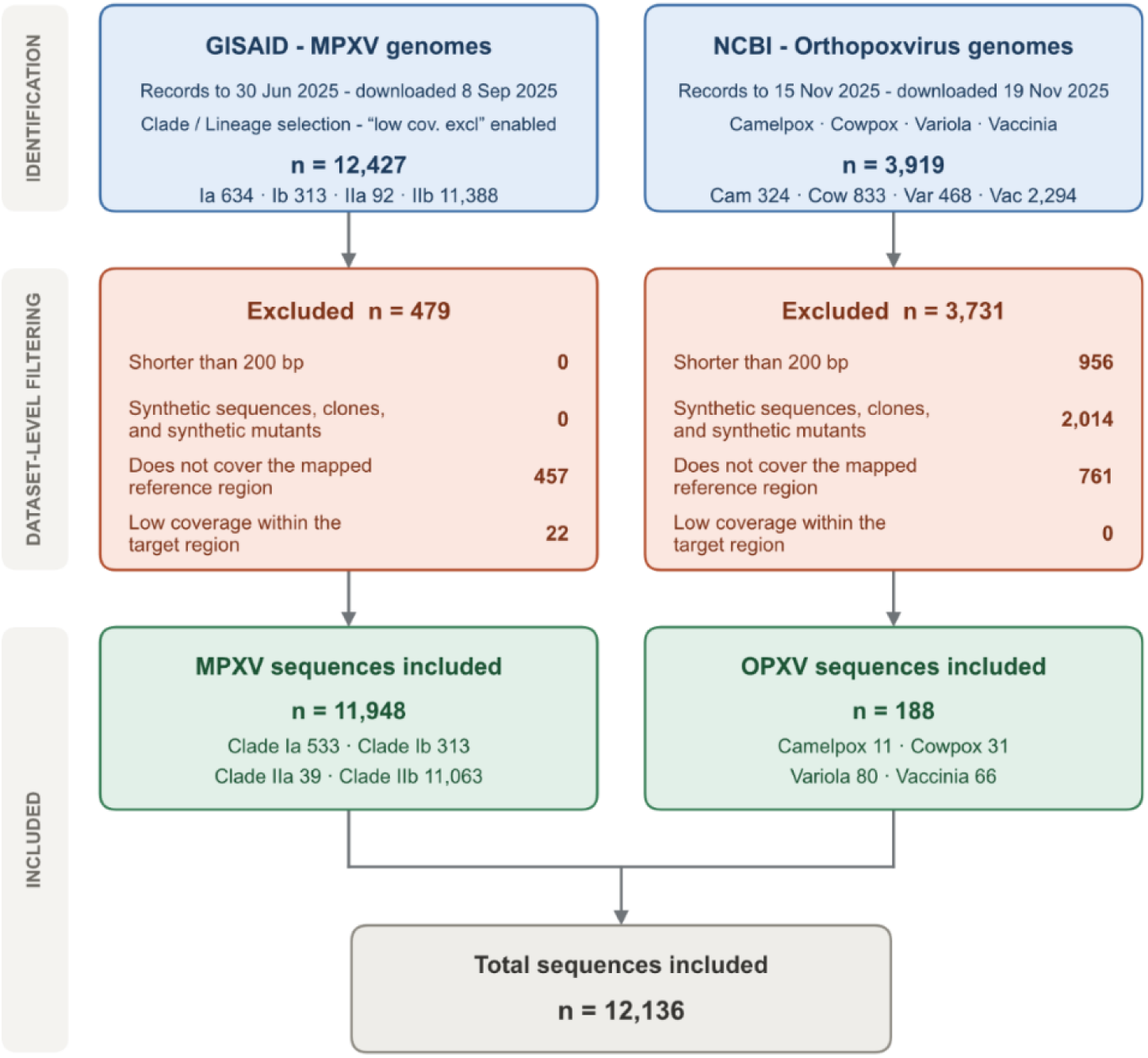
Dataset-level sequence selection for the bioinformatic analyses

MPXV genomes were retrieved from GISAID and Orthopoxvirus genomes from NCBI and filtered against four predefined dataset-level criteria. Counts reconcile Table 2 (retrieved) with the “No. sequences” column of Table 4 (included). All 313 Clade Ib genomes passed the dataset-level quality and coverage filters applied to the mapped reference region. However, because the characteristic Clade Ib deletion overlaps the Clade I assay target, none contained the complete target region required for Clade I assay-level analysis; all were consequently classified as predicted non-reactive for that target. Dataset-level coverage of the mapped reference region is distinct from assay-level target reactivity; assay-specific analysable and predicted-reactive counts are reported in Table 4, and the Clade Ib deletion overlapping the Clade I assay target is reported in Table 6.

Under the bioinformatic criteria, the evaluated assays showed broad target coverage and no potential off-target reactivity after filtering and mismatch assessment. As summarised in Table 4, all target-region analysable MPXV Clade Ia, MPXV Clade II, and selected OPXV sequences included in the respective analyses were predicted to produce the target reactivity patterns expected according to the assay interpretation framework presented in Table 6. No unexpected critical mismatch patterns were identified in the evaluated target regions for the described MPXV clades, except for a single substitution observed in the labelled-probe binding region of the general OPXV assay in 122 MPXV Clade Ia sequences. This variant was therefore selected for subsequent laboratory evaluation using synthetic DNA constructs. The identifiers of the sequences retrieved from NCBI and included in the bioinformatic analysis are provided in Supplementary File S2. The corresponding available sequence metadata, along with the sequence identifiers for sequences obtained from GISAID, are provided in Supplementary File S3. These findings reflect predicted target coverage only and do not establish target-specific analytical sensitivity.

Accordingly, a specific dsDNA gBlock representing the reference MPXV Clade Ia sequence pattern in the OPXV PCR assay target region was generated for the subsequent sequence-variant comparison (gBlock_WT). This reference construct spanned positions 54,573–54,872 of the MPXV reference genome (GenBank accession NC_003310). A second dsDNA construct incorporating the potentially critical mismatch identified in the bioinformatic analysis was generated as the sequence-variant construct (gBlock_mutation), corresponding to positions 54,556–54,855 of MPXV genome PQ221867. Testing of both gBlocks was performed at QIAGEN’s BSL-2 facilities in Barcelona, Spain. The gBlock_WT construct was evaluated at concentrations ranging from 1 × 10³ to 1 × 10² copies/mL, with five replicates tested at each concentration. The lowest tested concentration at which all five replicates remained reactive was 3.16 × 10² copies/mL, defining the reference concentration for the wild-type construct. To evaluate the effect of the observed sequence variant on OPXV target reactivity, the gBlock_mutation construct was tested at three times this reference concentration, corresponding to 1 × 10³ copies/mL. At this concentration, the gBlock_mutation construct was reactive in all five replicates, with a mean Ct value of 35.72. The gBlock_WT construct, tested at the same concentration (1 × 10³ copies/mL) for direct comparison, was also reactive in all five replicates, with a mean Ct value of 35.74. No reduction in observed OPXV target reactivity was identified for the evaluated sequence variant relative to the reference construct at the matched concentration. This experiment was designed to assess the effect of the selected sequence pattern on OPXV target reactivity and did not establish the analytical sensitivity of the complete panel or of the two clade-specific assays. All individual QIAstat-Dx® VV Panel cartridge results from this experiment are provided in Supplementary File S4.

### Laboratory evaluation

All QIAstat-Dx® VV Panel cartridge results, from QCMD and characterised MPXV specimens testing, including Ct values, are shown in Table 5 and in Supplementary File 4.

**Table 5.** Results obtained using QIAstat-Dx® VV Panel cartridges.

| **Panel/set<sup>1</sup>** | **Sample** | **Sample description<sup>2</sup>** | **Sample status (detection frequency)<sup>3</sup>** | **QIAstat-Dx® Ct result, mean (SD) where applicable<sup>4</sup>** |  |  |
|  |  |  |  | **OPXV** | **MPXV Clade I** | **MPXV Clade II** |
|---|---|---|---|---|---|---|
| QCMD POX22 | S2-01 | Monkeypox Clade I | CORE (FD) | 24.70 (0.57) | 23.55 (0.78) | Negative |
|  | S2-02 | Cowpox | EDUC. (Negative) | 23.40 (1.84) | Negative | Negative |
|  | S2-03 | Monkeypox Clade IIb | CORE (FD) | 31.10 (0.00) | Negative | 30.05 (0.07) |
|  | S2-04 | Monkeypox Clade IIb | CORE (FD) | 36.30 (2.97) | Negative | 35.05 (3.46) |
|  | S2-05 | Vaccinia | EDUC. (Negative) | 28.25 (0.35) | Negative | Negative |
|  | S2-06 | Monkeypox Clade I | CORE (FD) | 33.45 (0.49) | 32.35 (0.78) | Negative |
|  | S2-07 | Monkeypox Clade I | EDUC. (D) | 37.60 (1.70) | 37.40 (2.40) | Negative |
|  | S2-08 | Monkeypox Clade I | CORE (FD) | 27.10 (4.10) | 26.35 (4.74) | Negative |
|  | S2-09 | Negative | CORE (Negative) | Negative | Negative | Negative |
|  | S2-10 | Monkeypox Clade I | CORE (FD) | 19.45 (0.21) | 17.85 (0.07) | Negative |
| QCMD POX23 | C1B-01 | Cowpox | EDUC. (Negative) | 25.55 (1.63) | Negative | Negative |
|  | C1B-02 | Monkeypox Clade IIb | CORE (FD) | 25.95 (0.07) | Negative | 25.50 (0.28) |
|  | C1B-03 | Negative | CORE (Negative) | Negative | Negative | Negative |
|  | C1B-04 | Monkeypox Clade IIb | CORE (FD) | 34.40 (0.99) | Negative | 33.65 (0.07) |
|  | C1B-05 | Monkeypox Clade IIb | CORE (FD) | 30.10 (0.99) | Negative | 29.60 (0.99) |
|  | C1B-06 | Vaccinia | EDUC. (Negative) | 30.15 (0.64) | Negative | Negative |
|  | C1B-07 | Monkeypox Clade I | EDUC. (D) | 34.75 (1.20) | 34.40 (0.99) | Negative |
|  | C1B-08 | Monkeypox Clade IIb | EDUC. (D) | 37.50 (N/A)<sup>5</sup> | Negative | 37.20 (1.13) |
|  | C1B-09 | Monkeypox Clade IIb | CORE (FD) | 23.30 (0.57) | Negative | 22.65 (0.35) |
|  | C1B-10 | Monkeypox Clade I | CORE (FD) | 32.50 (0.00) | 31.45 (0.07) | Negative |
| QCMD POX24 | S-01 | Monkeypox Clade IIb | CORE (FD) | 20.90 (0.42) | Negative | 20.85 (0.35) |
|  | S-02 | Monkeypox Clade I | EDUC. (FD) | 35.95 (1.48) | 34.60 (0.71) | Negative |
|  | S-03 | Monkeypox Clade IIb | CORE (FD) | 28.00 (N/A)<sup>6</sup> | Negative | 27.60 (N/A)<sup>6</sup> |
|  | S-04 | Cowpox | EDUC. (Negative) | 24.00 (0.28) | Negative | Negative |
|  | S-05 | Negative | CORE (Negative) | Negative | Negative | Negative |
|  | S-06 | Monkeypox Clade IIb | EDUC. (FD) | 36.70 (0.14) | Negative | 36.55 (1.63) |
|  | S-07 | Monkeypox Clade I | CORE (FD) | 31.70 (0.71) | 30.95 (0.92) | Negative |
|  | S-08 | Monkeypox Clade IIb | CORE (FD) | 24.90 (0.42) | Negative | 24.45 (0.64) |
|  | S-09 | Vaccinia | EDUC. (Negative) | 30.00 (0.28) | Negative | Negative |
|  | 24S-10 | Monkeypox Clade IIb | CORE (FD) | 34.00 (0.57) | Negative | 32.30 (0.71) |
| QCMD POX25 | 25S-01 | Monkeypox Clade IIb | CORE (FD) | 25.50 (0.85) | Negative | 25.20 (0.85) |
|  | 25S-02 | Monkeypox Clade IIb | CORE (FD) | 27.25 (1.77) | Negative | 27.05 (1.48) |
|  | 25S-03 | Monkeypox Clade I | CORE (FD) | 34.45 (1.20) | 33.90 (1.41) | Negative |
|  | 25S-04 | Monkeypox Clade IIb | CORE (FD) | 37.70 (1.70) | Negative | 35.70 (0.57) |
|  | 25S-05 | Vaccinia | EDUC. (Negative) | 30.00 (0.28) | Negative | Negative |
|  | 25S-06 | Negative | CORE (Negative) | Negative | Negative | Negative |
|  | 25S-07 | Cowpox | EDUC. (Negative) | 23.75 (0.07) | Negative | Negative |
|  | 25S-08 | Monkeypox Clade IIb | EDUC. (ID) | 36.50 (N/A)<sup>5</sup> | Negative | 38.15 (1.63) |
|  | 25S-09 | Monkeypox Clade I | CORE (FD) | 30.70 (0.57) | 29.55 (1.06) | Negative |
|  | 25S-10 | Monkeypox Clade IIb | CORE (FD) | 33.00 (1.13) | Negative | 32.60 (0.85) |
| Characterised MPXV specimens; | 2a TNP | Monkeypox Clade IIa | N/A | 36.4 | Negative | 38.0 |
|  | 2b (P-900) | Monkeypox Clade IIb | N/A | 36.4 | Negative | 35.9 |
|  | Sudan 1a | Monkeypox Clade Ia | N/A | 32.0 | 34.2 | Negative |
|  | MSF-6 1a | Monkeypox Clade Ia | N/A | Negative | 36.1 | Negative |
|  | 1b P38 | Monkeypox Clade Ib | N/A | 36.7 | Negative | Negative |
|  | 1b PK28 | Monkeypox Clade Ib | N/A | 36.2 | Negative | Negative |

1.- QCMD Panels were tested in duplicate in QIAGEN’s (Barcelona, Spain) facilities. Characterised MPXV research specimens were tested in single replicate in the Robert Koch Institute (Berlin, Germany) facilities.
2.- QCMD sample descriptions correspond to the information provided by the supplier (QCMD, Glasgow, Scotland). Descriptions of the characterised MPXV research specimens correspond to the internal laboratory nomenclature.
3.- According to QCMD instructions, the sample status (CORE and EDUCATIONAL (EDUC.)) and the Detection Frequency (FD= Frequently Detected; ID= Infrequently Detected; D= Detected) correspond to the sample characteristics according to the supplier’s evaluation, based on scientific information, clinical relevance, current literature and/or professional clinical guidelines, together with their frequency of detection based on the peer group consensus of all qualitative results returned from the different participants.
4.– Values are mean Ct (SD) of reactive replicates. N/A: Not applicable. See Supplementary File 4 for further details on the QIAstat-Dx® performance on the individual QIAstat-Dx® cartridge runs.
5.– Target reactive in 1 of 2 replicates; the second replicate was non-reactive for this target.
6.– Single valid replicate; the second run (POX24S-03-rep1) was excluded due to complete cartridge failure.

The QCMD panels included representative materials containing MPXV Clade Ia, MPXV Clade II, Vaccinia virus (VACV), and Cowpox virus (CPXV), together with negative control materials. Across the four QCMD panels, all MPXV-, CPXV-, and VACV-containing materials produced the expected target-reactivity pattern in at least one valid replicate. For the evaluated MPXV Clade I and Clade II materials, the observed clade-associated target-reactivity patterns were consistent with the expected panel interpretation, including for materials with relatively high Ct values. These observations do not establish analytical sensitivity. None of the negative control materials generated target reactivity, and no reactivity with other on-panel targets was observed in any valid QIAstat-Dx® VV Panel cartridge run.

Among the 80 QCMD cartridge runs, one run resulted in complete cartridge failure affecting all targets and controls (POX24S-03-rep1) and was excluded from the calculation of mean Ct values and subsequent analyses. This descriptive observation was not intended as an estimate of cartridge reliability. In addition, two runs generated valid MPXV-reactive results in the presence of an internal-control warning (POX22S2-08-rep1 and POX22S2-04-rep1). Both results were retained in the analysis in accordance with the QIAstat-Dx® VV Panel handbook. These cartridge-level observations and control-related anomalies are reported in Supplementary File S4 to ensure consistency between the manuscript and the cartridge-level data.

Furthermore, five out of six characterised MPXV research specimens representing different MPXV genotypes (two MPXV Clade Ia, two Clade Ib and two Clade II) provided by the Robert Koch Institute (Berlin, Germany) showed the expected target reactivity. Both Clade IIa and Clade IIb samples showed the expected reactivity by both the general OPXV assay and the Clade II-specific assay, with Ct values around 36–38. In the case of Clade I, sample MSF-6 (Clade Ia) was detected only by the Clade I-specific assay due to low viral load, which highlights reduced OPXV reactivity at low template. The two characterised Clade Ib research specimens (P38 and PK28) produced the predicted OPXV-only reactivity pattern in single-replicate testing, with OPXV Ct values of 36.2 and 36.7. Consistent with bioinformatic prediction, Clade Ib was not reactive with the MPXV Clade I assay (see ‘Single-target dependence of MPXV Clade Ib’). Taken together, the bioinformatic and laboratory results showed the expected target reactivity patterns of the MPXV Clade I, MPXV Clade II and general OPXV assays across the evaluated MPXV clades and other OPXV species, as summarised in Table 6.

**Table 6.** Summary of predicted and observed MPXV and OPXV target-reactivity patterns.

| **PCR assay** | **Description** | **MPXV Clade Ia** | **MPXV Clade Ib** | **MPXV Clade IIa** | **MPXV Clade IIb** | **General OPXV<sup>1</sup>** |
|---|---|---|---|---|---|---|
| MPXV Clade I assay | The CDC-derived Clade I assay was designed before the emergence of Clade Ib. The characteristic Clade Ib deletion overlaps the assay target region, resulting in predicted non-reactivity for Clade Ib, while the evaluated Clade Ia sequences remained predicted reactive. | Reactive | Non-reactive | Non-reactive**<sup>2</sup>** | Non-reactive**<sup>2</sup>** | Non-reactive |
| MPXV Clade II assay | The CDC-derived Clade II assay was designed to support differentiation of MPXV Clade II from Clade I and the evaluated non-MPXV OPXV species. | Non-reactive | Non-reactive | Reactive | Reactive | Non-reactive |
| General OPXV assay | The general OPXV assay was predicted to be reactive with all target-region analysable MPXV and non-MPXV OPXV sequences evaluated in the study. | Reactive | Reactive | Reactive | Reactive | Reactive |

1.- The evaluated general OPXV group comprised the non-MPXV Orthopoxvirus species included in the bioinformatic dataset, as reported in Table 4.
2.- As described in the CDC source document [9], the MPXV Clade I assay may also bind to Clade II genomes; however, a deletion of three consecutive nucleotides in the labelled-probe region is expected to support non-reactivity with Clade II sequences. In the QIAstat-Dx® VV Panel, weak amplification signals are additionally addressed through the software interpretation checkpoint described in the text.

Results shown in this table describe analytical target reactivity patterns observed or expected under the study conditions. They are not intended for diagnostic interpretation, patient management, or public-health decision-making.

### Single-target dependence of MPXV Clade Ib

Bioinformatic analysis demonstrated that all analysed Clade Ib genomes were predicted to be reactive solely through the OPXV assay because the characteristic D14L gene deletion removes the target region of the Clade I assay. Single-replicate testing of two characterised Clade Ib research specimens produced the predicted OPXV-only reactivity pattern, with OPXV Ct values of 36.2 and 36.7. Notably, one independent low-template observation evaluated in this study showed loss of OPXV reactivity while a corresponding clade-specific target remained reactive (Clade I Ct 36.1). These observations occurred within the same approximate Ct range as the characterised Clade Ib specimens. Although analytical sensitivity was not assessed, the findings indicate that, unlike Clade Ia and Clade II lineages, Clade Ib lacks target redundancy and depends entirely on a single assay target. Consequently, for Clade Ib, non-reactivity of the single contributing OPXV target would result in no reactive MPXV/OPXV target on the panel. This single-target dependence represents a theoretical limitation at low template concentrations; however, the present study did not evaluate the frequency of OPXV target non-reactivity or establish analytical sensitivity for Clade Ib. Separately, an OPXV-only reactive result cannot distinguish Clade Ib from other OPXV species covered by the assay. Therefore, researchers should consider additional characterisation (e.g., an orthogonal PCR assay or sequencing) for specimens yielding an OPXV-only reactive result in a research or genetic surveillance context where Clade Ib is suspected.

## Discussion

In this study, we evaluated the predicted and observed analytical target reactivity of the QIAstat-Dx® VV Panel for MPXV and other OPXV, using a two-step procedure comprising bioinformatic analysis of the three included PCR assays and laboratory evaluation using EQA panels and characterised typed samples. Results demonstrated the expected target reactivity patterns across the evaluated MPXV and OPXV research materials, including several specimens associated with relatively high Ct values; these observations should not be interpreted as an assessment of analytical sensitivity.

Under the predefined bioinformatic filtering and mismatch-assessment criteria, the evaluated MPXV Clade Ia, MPXV Clade II, and OPXV sequences showed complete predicted target reactivity, with no plausible off-target candidates remaining after filtering and mismatch assessment (see Results, Table 4).

There was a single mutation observed in a subset of MPXV Clade Ia genomes within the labelled probe binding region of the OPXV assay. However, subsequent laboratory testing demonstrated that the evaluated variant did not reduce observed OPXV target reactivity under the tested conditions. These findings indicate that the evaluated OPXV target reactivity pattern was maintained despite the examined sequence variant. In addition, using multiple assay targets may help maintain the expected MPXV/OPXV target-reactivity patterns when naturally occurring sequence variation emerges.

These bioinformatic predictions were subsequently evaluated using QCMD materials, synthetic constructs, and characterised MPXV research specimens, and the observed target reactivity patterns were consistent with the expected assay behaviour across the evaluated materials. Notably, MPXV Clade Ib is predicted to be non-reactive with the evaluated CDC-derived MPXV clade-specific assay targets and, within the panel, shows reactivity solely through the general OPXV assay, as discussed above and in the section ‘Limitations’ below [9,10]. Several evaluated specimens associated with relatively high Ct values illustrated the value of incorporating complementary assay targets within a multiplex design. Notably, in the MSF-6 Clade Ia specimen, the Clade I-specific target remained reactive while the general OPXV target was non-reactive. This observation illustrates the potential value of a multi-target design for MPXV target reactivity assessment: in low-template specimens, one assay target may remain reactive when another target is not detected. However, this benefit is not uniform across all MPXV lineages, as discussed further below.

The present study also illustrates how genomic surveillance activities embedded within an operational early-warning framework can support proactive analytical assessment of emerging viral variants. Although EWS performance was not evaluated, genetic surveillance signals associated with the emergence and expansion of MPXV Clade Ib triggered the bioinformatic and laboratory investigations reported here. This demonstrates that the value of surveillance extends beyond documenting pathogen spread to identifying genetic changes capable of influencing molecular assay behaviour. Such signals can be translated into analytical evidence supporting continued monitoring of assay robustness as pathogen populations evolve.

The detection of MPXV can be achieved using multiple methods, including identification of viral particles, antigen- or antibody-based assays, mass-spectrometry-based methods, and nucleic acid-based techniques targeting virus-specific genomic regions [24]. However, the ongoing genetic variability of MPXV represents a critical consideration in the design of assays that maintain consistent target reactivity. In particular, the detection and differentiation of MPXV from closely related Orthopoxviruses, such as Camelpox, Cowpox, and Vaccinia viruses, remain one of the principal challenges within OPXV taxonomy.

For these reasons, evaluation of analytical target reactivity should consider both the breadth of genomic diversity represented in the analysed materials and the ability of assay targets to maintain the expected reactivity patterns as viral populations evolve. Several studies have examined MPXV- and OPXV-targeted molecular methods from analytical and methodological perspectives. Mills et al. (2023) characterised the reactivity patterns of MPXV- and OPXV-specific PCR assays, including the CDC MPXV Clade I and Clade II assays, across a range of specimen types and target configurations, illustrating the value of assessing multiple assay targets when evaluating viral genomic diversity [25]. Similarly, Elbaz et al. (2023) compared the analytical characteristics of different MPXV PCR methods [26], while Romero-Ramírez et al. (2025) evaluated the performance characteristics of molecular MPXV detection technologies [27]. In addition, Qu et al. (2024) assessed multiple laboratory approaches for MPXV nucleic acid detection and characterisation, demonstrating the value of complementary analytical strategies [28]. Collectively, these studies highlight the importance of evaluating analytical target reactivity patterns in the context of ongoing MPXV evolution and expanding genomic diversity. In this context, this study provides a research-use framework for investigating complementary MPXV and OPXV target reactivity patterns through a combination of bioinformatic analyses and laboratory evaluation of characterised research materials.

Another example highlighting the importance of genomic signal monitoring is the report of three locally acquired Clade I mpox cases in California in October 2025 [29]. Epidemiological investigations concluded that the three cases were unrelated; however, the absence of international travel strongly suggested community-level person-to-person transmission. Although public health authorities assessed the overall risk as low, enhanced surveillance and contact tracing measures were implemented. This case underscores the continued need for vigilant MPXV surveillance to prevent future outbreaks.

It is important to understand the genetic diversity of pathogens, including the emergence of new pathogen genotypes or strains of concern. Most recently, on 7 December 2025, an inter-clade recombinant involving Clades IIb and Ib was reported in the United Kingdom from a travel-associated sample collected after return from Asia [30]. This conclusion was based on both initial phylogenetic analysis and competitive mapping, which revealed that the consensus sequence was distinct from known Clade Ib sequences, whereas specific regions showed greater similarity to Clade IIb reference sequences. The sequence was submitted to the European Nucleotide Archive (ENA) database under assembly name MPXV_UK_2025_GD25-156 and can be found in the NCBI Nucleotide database under GenBank ID OZ375330.1. To explore the implications of this recombinant for the panel’s predicted target reactivity, we additionally analysed its sequence using the same bioinformatic parameters applied in the inclusivity analysis. Results indicated predicted reactivity through the OPXV assay; based on the interpretation framework of the panel, this reactivity pattern is not assignable to a specific MPXV clade and cannot distinguish Clade Ib from other Orthopoxviruses covered by the assay. This observation further illustrates the importance of evaluating individual assay target contributions when novel MPXV variants emerge.

### Panel limitations

MPXV Clade Ib detection by QIAstat-Dx® VV Panel, the subclade behind the August 2024 PHEIC declaration [31], depends entirely on the general OPXV assay, and the current assay design does not support discrimination between Clade Ib and other OPXV species. Because no target redundancy is available for this lineage, loss of OPXV reactivity in a low-template sample would leave no reactive target. This target-region limitation may also affect assays that use the same CDC-derived oligonucleotide sequences without an additional Clade Ib-reactive MPXV-specific target [9].

An additional limitation concerns genetic variation within Clade II. Based on the CDC alert from September 2022, a small number of Clade II genomes were found to lack the TNF receptor gene, resulting in a loss of expected reactivity with the CDC Clade II target and, by extension, the QIAstat-Dx® VV Panel Clade II assay [32]. Although this genetic pattern has not spread over time, its potential re-emergence cannot be excluded.

Furthermore, under the CDC-derived assay design, the expected non-reactivity of the MPXV Clade I assay with Clade II sequences depends on a deletion of three consecutive nucleotides in the labelled-probe binding region [9]. Although this genetic pattern is expected to support non-reactivity with the Clade II target region, weak amplification may occur with the chemistry implemented in the integrated QIAstat-Dx® cartridge. An additional software checkpoint was therefore introduced in the 2024 QIAstat-Dx® VV Panel software configuration to flag such weak amplification signals.

### Study limitations

This study has several limitations. Analytical sensitivity, limit of detection, and diagnostic performance were not evaluated. The six characterised MPXV research specimens were tested in single replicates, including only two Clade Ib specimens, which limits conclusions regarding the reproducibility and generalisability of the observed target-reactivity patterns. The bioinformatic results depended on the quality, completeness, taxonomic annotation, and representativeness of sequences available in GISAID and NCBI at the predefined cut-off dates, and sequences without adequate target-region coverage could not be assessed. The mismatch criteria were applied as conservative predictive rules, but most identified sequence variants were not evaluated experimentally. Finally, the synthetic-construct experiment assessed one selected OPXV-target sequence variant under controlled conditions and did not establish the analytical sensitivity of the assay or the complete panel.

The observations obtained with MSF-6 and selected QCMD materials further indicate that individual assay targets within a multiplex design may differ in reactivity at low template concentrations. However, these descriptive observations do not support conclusions regarding comparative target sensitivity or the probability of target non-reactivity. The potential value of multi-target designs has also been described for other QIAstat-Dx® panels by Peñarrubia et al. [33–35].

## Conclusion

The present study evaluated the predicted and observed target reactivity patterns of the QIAstat-Dx® VV Panel across a diverse collection of MPXV and OPXV research materials. The findings characterize the panel’s predicted target coverage and observed analytical reactivity under the research conditions described, illustrating the complementary roles of bioinformatic surveillance and laboratory evaluation in assessing assay target reactivity as MPXV genomic diversity evolves.

The bioinformatic assessments predicted target-reactivity patterns consistent with differentiation of the evaluated MPXV Clade Ia and Clade II sequences from the non-MPXV Orthopoxvirus species included in the study, with Clade Ib representing an exception to this clade-level differentiation pattern. Reactivity with Clade Ib depends entirely on the general OPXV assay, without an additional reactive MPXV clade-specific target. This limitation reflects the evaluated CDC-derived target design and may also affect assays using the same oligonucleotide sequences without an additional Clade Ib-reactive MPXV-specific target. The predicted and observed reactivity patterns should therefore be interpreted in the context of the contributions and limitations of the individual assay targets.

Overall, these findings highlight the importance of periodically reassessing molecular assay target reactivity through the integration of genomic surveillance and targeted laboratory evaluation, particularly when emerging lineages show reactivity with only one of the available assay targets. Such an approach can support continued assessment of assay target reactivity as additional MPXV and OPXV sequence diversity becomes available, while laboratory confirmation remains necessary for variants predicted to affect oligonucleotide binding.

The QIAstat-Dx® VV Panel evaluated in this study is a Research Use Only product. The authors do not recommend or endorse its use for diagnostic purposes or patient management. The findings are limited to predicted and observed analytical target reactivity under the research conditions described and do not establish diagnostic performance.

## Competing interests

Jarosław Wełeszczuk, Jagoda Pierścińska, Barbara Kosińska-Selbi, Justyna Kowalczyk, Sven Reister, Luis Peñarrubia, Gemma Pueyo, Sara Jiménez-Guzmán, Àfrica Arroyo, Francesc Benitez and Anna Blacha are employees of QIAGEN.

Davide Manissero and Marc Destito are former employees of QIAGEN and are currently affiliated with Oxford Nanopore Technologies, Oxford, United Kingdom and Otsuka Novel Products GmbH, Munich, Germany, respectively. They were not employed by QIAGEN when this manuscript was submitted.

Arnold Bosman is director of Transmissible BV, which is contracted by QIAGEN to operate and to advise on the ongoing development of QIAGEN’s early-warning signal service. His contribution to this manuscript was made within that paid engagement, as an external subject-matter expert and co-author. This commercial relationship is declared here as a competing interest.

The study evaluated a Research Use Only product developed by QIAGEN.

## Acknowledgements

We gratefully acknowledge all data contributors, i.e., the authors and their originating laboratories responsible for obtaining the specimens, and their submitting laboratories for generating the genetic sequence and metadata and sharing these data via the GISAID Initiative, on which this research is based.

The authors acknowledge Andreas Nitsche, Janine Michel and Andreas Puyskens from the German Consultant Laboratory for Poxviruses (ZBS 1, Robert Koch Institute, Berlin, Germany) for their contributions to the development and validation of detection approaches used in this study.

The authors acknowledge Marti Juanola-Falgarona and Riccardo Alagna, whose efforts at QIAGEN have significantly contributed to the enhancement of the EWS.

## Supporting Information

Supplementary File S1 - BLAST-based assessment of potential off-target reactivity

Supplementary File S2 - Identifiers of sequences used in the study

Supplementary File S3 - Metadata for GISAID sequences

Supplementary File S4 - QIAstat-Dx raw data

## References

1. Wenham C, Eccleston-Turner M. Monkeypox as a PHEIC: implications for global health governance. Lancet. 2022;400(10369):2169–2171. doi: 10.1016/S0140-6736(22)01437-4.

2. Callaby H, Belfield A, Otter AD, Atkinson B, Reynolds R, Roberts H, et al. MPOX: current knowledge and understanding—a scoping review. FEMS Microbiol Rev. 2025;49:fuaf025. doi: 10.1093/femsre/fuaf025.

3. World Health Organization. 2022–26 mpox outbreak: global trends. Geneva: WHO; 2026. Available from: https://worldhealthorg.shinyapps.io/mpx_global/. Accessed 25 Mar 2026.

4. Reed KD, Melski JW, Graham MB, Regnery RL, Sotir MJ, Wegner MV, et al. The detection of monkeypox in humans in the Western Hemisphere. N Engl J Med. 2004;350(4):342–350. doi: 10.1056/NEJMoa032299.

5. Cabanillas B, Murdaca G, Guemari A, Torres MJ, Azkur AK, Aksoy E, et al. A compilation answering 50 questions on monkeypox virus and the current monkeypox outbreak. Allergy. 2023;78(3):639–662. doi: 10.1111/all.15633.

6. World Health Organization. Mpox. Geneva: WHO; 2024. Available from: https://www.who.int/news-room/fact-sheets/detail/mpox. Accessed 25 Mar 2026.

7. Nachega JB, Mohr EL, Dashraath P, Mbala-Kingebeni P, Anderson JR, Myer L, et al. Mpox in pregnancy—risks, vertical transmission, prevention, and treatment. N Engl J Med. 2024;391(14):1267–1270. doi: 10.1056/NEJMp2410045.

8. Khalil A, Samara A, O’Brien P, Morris E, Draycott T, Lees C, et al. Monkeypox and pregnancy: what do obstetricians need to know? Ultrasound Obstet Gynecol. 2022;60(1):22–27. doi: 10.1002/uog.24968.

9. Centers for Disease Control and Prevention. Non-variola Orthopoxvirus generic real-time PCR test. CDC; 2024 Jun 6. Available from: https://www.cdc.gov/monkeypox/media/pdfs/2024/08/Non-variola-Orthopoxvirus-Generic-Real-Time-PCR-Test.pdf. Accessed 6 Jun 2025.

10. Li Y, Zhao H, Wilkins K, Hughes C, Damon IK. Real-time PCR assays for the specific detection of monkeypox virus West African and Congo Basin strain DNA. J Virol Methods. 2010;169(1):223–227. doi: 10.1016/j.jviromet.2010.07.012.

11. Camacho C, Coulouris G, Avagyan V, Ma N, Papadopoulos J, Bealer K, Madden TL. BLAST+: architecture and applications. BMC Bioinformatics. 2009;10:421. doi: 10.1186/1471-2105-10-421.

12. Luan J, Ba J, Liu B, Xu X, Shu D. Monitoring, early warning, and forecasting of global infectious diseases. J Biosaf Biosecur. 2022;4(2):98–104. doi: 10.1016/j.jobb.2022.06.001.

13. Li Z, Meng F, Wu B, Kong D, Geng M, Qiu X, et al. Reviewing the progress of infectious disease early warning systems and planning for the future. BMC Public Health. 2024;24:3080. doi: 10.1186/s12889-024-20537-2.

14. Villanueva-Miranda I, Xiao G, Xie Y. Artificial intelligence in early warning systems for infectious disease surveillance: a systematic review. Front Public Health. 2025;13:1609615. doi: 10.3389/fpubh.2025.1609615.

15. Santos PD, Ziegler U, Szillat KP, Szentiks CA, Strobel B, Skuballa J, et al. In action—an early warning system for the detection of unexpected or novel pathogens. Virus Evol. 2021;7(2):veab085. doi: 10.1093/ve/veab085.

16. O’Leary NA, Cox E, Holmes JB, Anderson WR, Falk R, Hem V, et al. Exploring and retrieving sequence and metadata for species across the tree of life with NCBI Datasets. Sci Data. 2024;11(1):732. doi: 10.1038/s41597-024-03571-y.

17. Khare S, Gurry C, Freitas L, Schultz MB, Bach G, Diallo A, et al. GISAID’s role in pandemic response. China CDC Wkly. 2021;3(49):1049–1051. doi: 10.46234/ccdcw2021.255.

18. Schoch CL, Ciufo S, Domrachev M, Hotton CL, Kannan S, Khovanskaya R, et al. NCBI taxonomy: a comprehensive update on curation, resources and tools. Database (Oxford). 2020;2020:baaa062. doi: 10.1093/database/baaa062.

19. Geneious Prime. Version 2025.2.2. Auckland: Biomatters Ltd; 2025. Available from: https://www.geneious.com.

20. Kosińska-Selbi B, Kowalczyk J, Pierścińska J, Wełeszczuk J, Peñarrubia L, Reniewicz J, Suryaprakash V, Diaz-Hernandez R, Juanola-Falgarona M, Blacha A. Comprehensive and innovative post-market surveillance system for atypical respiratory pathogens detecting qPCR panel. PLoS ONE. 2026;21(8):e0349967. doi: 10.1371/journal.pone.0349967.

21. Elbe S, Buckland-Merrett G. Data, disease and diplomacy: GISAID’s innovative contribution to global health. Glob Chall. 2017;1:33–46. doi: 10.1002/gch2.1018.

22. US Food and Drug Administration. Policy for evaluating impact of viral mutations on COVID-19 tests (revised). FDA; Jan 2023. Available from: https://www.fda.gov. Accessed 25 Mar 2026.

23. Michel J, Targosz A, Rinner T, Bourquain D, Brinkmann A, Sacks JA, et al. Evaluation of 11 commercially available PCR kits for the detection of monkeypox virus DNA. Euro Surveill. 2022;27(45):2200816. doi: 10.2807/1560-7917.ES.2022.27.45.2200816.

24. Ghate SD, Suravajhala P, Patil P, Vangala RK, Shetty P, Rao RSP. Molecular detection of monkeypox and related viruses: challenges and opportunities. Virus Genes. 2023;59(3):343–350. doi: 10.1007/s11262-023-01975-3.

25. Mills MG, Juergens KB, Gov JP, McCormick CJ, Sampoleo R, Kachikis A, et al. Evaluation and clinical validation of monkeypox virus real-time PCR assays. J Clin Virol. 2023;159:105373. doi: 10.1016/j.jcv.2022.105373.

26. Elbaz M, Halutz O, Ali Y, Adler A. Diagnosis of monkeypox infection: validation of two diagnostic kits using RT-PCR. J Virol Methods. 2023;312:114653. doi: 10.1016/j.jviromet.2022.114653.

27. Romero-Ramirez A, Somasundaran A, Kontogianni K, Parkes J, Hussain Y, Gould S, et al. Diagnostic accuracy of Xpert® Mpox and STANDARD™ M10 MPX/OPX. J Infect. 2025;90(2):106413. doi: 10.1016/j.jinf.2025.106413.

28. Qu J, Zhang X, Liu K, Li Y, Wang T, Fang Z, et al. Comparative evaluation of three diagnostic assays for human monkeypox. Viruses. 2024;16(8):1286. doi: 10.3390/v16081286.

29. CIDRAP. With 3rd case of locally acquired clade I mpox in California, officials warn of community spread. 2025 Oct 20. Available from: https://www.cidrap.umn.edu/mpox/3rd-case-locally-acquired-clade-1-mpox-california-officials-warn-community-spread. Accessed 25 Nov 2025.

30. Virological. Inter-clade recombinant mpox virus detected in England. 2026 Jan 8. Available from: https://virological.org/t/inter-clade-recombinant-mpox-virus-detected-in-england-in-a-traveller-recently-returned-from-asia/1015. Accessed 25 Mar 2026.

31. World Health Organization. WHO Director-General declares mpox outbreak a public health emergency of international concern. 2024 Aug 14. Available from: https://www.who.int/news/item/14-08-2024-who-director-general-declares-MPOX-outbreak-a-public-health-emergency-of-international-concern. Accessed 25 Mar 2026.

32. Centers for Disease Control and Prevention. Lab alert: MPXV TNF receptor gene deletion may lead to false-negative results. 2022 Sep 2. Available from: https://www.cdc.gov/locs/2022/09-02-2022-lab-alert-MPXV_TNF_Receptor_Gene_Deletion_May_Lead_False_Negative_Results_Some_MPXV_Specific_LDTs.html. Accessed 25 Mar 2026.

33. Peñarrubia L, Ruiz M, Porco R, Rao SN, Juanola-Falgarona M, Manissero D, et al. Multiple assays in a real-time RT-PCR SARS-CoV-2 panel can mitigate the risk of loss of sensitivity by new genomic variants during the COVID-19 outbreak. Int J Infect Dis. 2020;97:225–229. doi: 10.1016/j.ijid.2020.06.027.

34. Peñarrubia L, Rao SN, Porco R, Varo M, Muñoz-Torrero P, Ortiz-Martinez F, et al. Detecting zoonotic Influenza A using QIAstat-Dx Respiratory SARS-CoV-2 panel for pandemic preparedness. Sci Rep. 2023;13:2833. doi: 10.1038/s41598-023-29838-9.

35. Peñarrubia L, Reister S, Jiménez-Guzmán S, Porco R, Congost-Teixidor C, Pueyo G, et al. Molecular diagnostics using the QIAstat-Dx syndromic device for covering avian influenza pandemic preparedness. Heliyon. 2024;10(23):e40645. doi: 10.1016/j.heliyon.2024.e40645.

